# SulfurScan: a tool for discovering polysulfide-compatible cysteine architectures across life

**DOI:** 10.64898/2026.11.23.768657

**Authors:** Christopher H. Switzer

## Abstract

Protein disulfide bonds are major structural and regulatory features of proteins. However, disulfide bonds may represent just the beginning of possible cysteine-cysteine linkages, as intramolecular protein polysulfides contain additional sulfur atoms between two cysteine residues to alter protein structure and function. The broader distribution of polysulfide sites is unknown because existing methods do not identify, at proteome scale, cysteine pairs that can accommodate extended sulfur bridges. We developed SulfurScan v0.9.3, a chemistry-guided structural analysis that evaluates cysteine-pair geometry against experimentally parameterised S1-S6 strain-energy profiles, local structural confidence and a static obstruction screen. SulfurScanBot v0.0.4-v0.0.7 applied this analysis to 21 structural proteomes spanning four Bacteria, four Archaea and thirteen Eukaryota. Approximately 21-45% of structurally analysed proteins contained at least one high-confidence candidate site. Archaeal proteomes showed a prominent 5.5-7.0 Å extended-distance population, reproduced independently in *Methanocaldococcus jannaschii, Methanothermus fervidus, Haloferax volcanii* and *Sulfolobus tengchongensis*. Extended sites occurred in defined functional groups including DNA repair, respiratory electron transfer, iron-sulfur and radical-SAM proteins, central metabolism, nitrogen assimilation and cofactor biosynthesis. Corrected evolutionary tracing produced 41,448 homologue-level comparisons and identified exact extended cysteine architectures retained across deep evolutionary time. The strongest site, Nth/MutY P0AB83 Cys187-Cys203, was retained in 4/4 bacterial, 4/4 archaeal and 11/13 eukaryotic proteomes, with an Sγ-Sγ separation of 6.40 ± 0.12 Å across 19 species. SulfurScan predicts structural capacity rather than chemical occupancy. These results nevertheless reveal a non-random, evolutionarily organised capacity for intramolecular polysulfide formation and nominate exact sites for experimental validation.

## Introduction

Disulfide bonds are a defining feature of protein structure and redox regulation, but they represent only one possible form of cysteine-cysteine connectivity. Reactive sulfur species, present throughout life, can insert additional sulfur atoms between cysteine residues to generate Cys-S-(S_n_)-S-Cys linkages [1-3]. Intramolecular polysulfides have been reported in proteins including SOD1, sulfide:quinone oxidoreductase and polysulfide-responsive transcriptional regulators, where the linkage is coupled to protein structure or activity [4-6]. These examples establish that folded proteins can accommodate extended sulfur connectivity but do not establish how widely this capacity is encoded across proteomes.

The feasibility of an intramolecular sulfur bridge depends on the three-dimensional separation and orientation of the cysteinyl sulfur atoms, the conformational strain of candidate sulfur chains, local steric constraints and confidence in the structural model. Nor does one static distance specify one sulfur stoichiometry: sulfur chains are flexible and the energetic ranges of different chain lengths overlap. A useful discovery tool must therefore preserve the distinction between structural compatibility and chemical occupancy.

We developed SulfurScan to identify protein cysteine pairs whose observed Sγ-Sγ geometry is energetically compatible with bridging by one or more intervening sulfane sulfur atoms. SulfurScanBot extends the same frozen calculation across complete structural proteomes, retains all pair-level results in a relational database and supports de-duplicated species, family and evolutionary analyses. Here we describe SulfurScan v0.9.3 and the SulfurScanBot v0.0.4-v0.0.7 analysis series, apply them to 21 structural proteomes and test whether extended cysteine architectures are abundant, functionally organised and conserved across deep evolutionary time.

## Results

### SulfurScan converts polysulfide chemistry into a reproducible structural test

SulfurScan v0.9.3 evaluates the capacity of a protein cysteine pair to accommodate one to six intervening sulfane sulfur atoms. Dimethyl-polysulfide models were minimised using the MM2 force field while terminal sulfur separation was constrained (Figure 1A) [7]. Each chain-length series was normalised to its own energy minimum, generating 340 distance-energy points across S1-S6 (Figure 1B). Dimethyl disulfide was analysed identically as the n = 0 reference, providing the strain-energy profile for a conventional disulfide bond. For each protein pair, SulfurScan calculates Sγ-Sγ distance and interpolates the relative strain energy for every accessible chain. A YES call requires at least one state with ΔE_strain_ ≤2.5 kcal mol^−1^; MAYBE requires at least one state ≤5.0 kcal mol^−1^ but no state ≤2.5 kcal mol^−1^; NO indicates no calculable state ≤5.0 kcal mol^−1^. A pair meeting YES or MAYBE energetic criteria is marked Obstructed when a non-hydrogen protein atom lies within 1.70 Å of the direct Sγ-Sγ path (Figure 1C).

**Figure 1.**
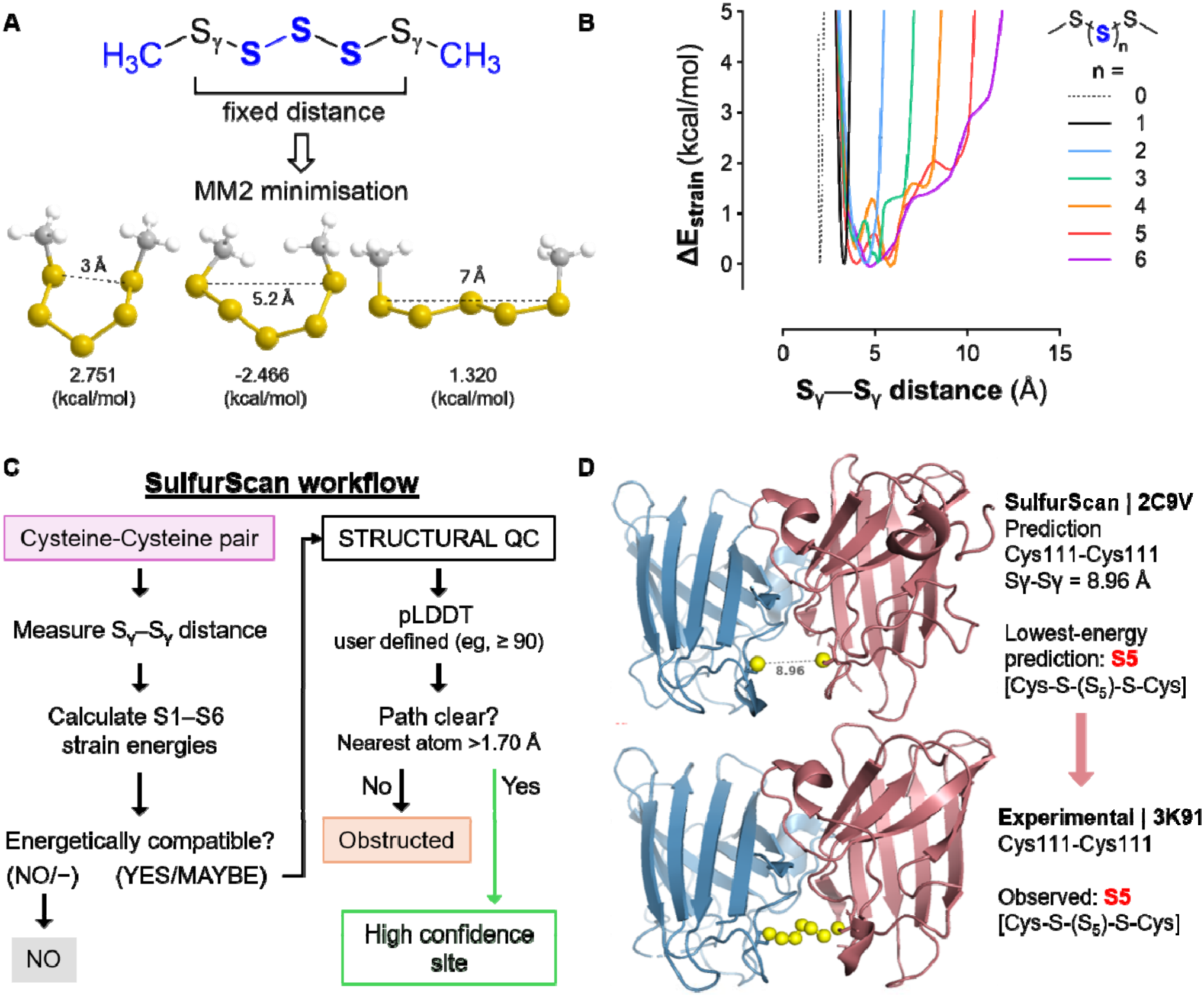
Chemical and computational basis of SulfurScan. **(A)** SulfurScan evaluates whether the spatial separation of two cysteine Sγ atoms can accommodate an intramolecular sulfur bridge. **(B)** Dimethyl polysulfide models were constrained across a range of terminal sulfur separations and minimised using MM2 to generate relative strain-energy profiles for S1–S6 linkages. **(C)** The workflow measures the Sγ–Sγ distance for each cysteine pair, calculates S1–S6 strain energies, assesses local structural confidence and tests whether the bridge path is sterically obstructed; unobstructed, energetically compatible pairs passing the user-defined pLDDT threshold are classified as high-confidence sites. **(D)** Validation is illustrated using human SOD1: SulfurScan analysis of the unmodified structure 2C9V identified Cys111–Cys111 as compatible with an S5 bridge, matching the experimentally observed Cys111-linked S5 structure in 3K91. Protein structures were rendered using PyMOL v3.0.3.

The program retains the complete S1-S6 energy vector because several chain lengths may be compatible with one static geometry. AlphaFold pLDDT is recorded independently at both cysteine endpoints and is used as a structural-confidence filter rather than an energetic term [8, 9]. The principal proteome analysis was further constrained to pLDDT ≥90 at both cysteines. Established polysulfide structures, including human SOD1 [4], SQOR [5] and polysulfide-responsive regulators [6], recovered the relevant cysteine pairs within SulfurScan-compatible structural space. For example, the 8.96 Å Cys111–Cys111 separation in human SOD1 (2C9V) was predicted by SulfurScan to favour an S5 linkage, corresponding to five intervening sulfane sulfur atoms. This prediction matches the experimentally resolved Cys–S–(S_5_)–S–Cys pentasulfane bridge in 3K91 (Figure 1D) [4].

### Polysulfide-compatible sites are widespread across structural proteomes

SulfurScanBot applied the frozen v0.9.3 calculation to 21 structural proteomes: four Bacteria, four Archaea and thirteen Eukaryota. The primary structural polysulfidome comprised canonical intrachain YES pairs with pLDDT ≥90 at both cysteines. AlphaFold fragment overlaps were de-duplicated using global protein coordinates, selecting the representation with the highest minimum endpoint pLDDT and then a non-obstructed record. All raw fragment results remained available for quality control.

Across species, approximately 21-45% of structurally analysed proteins contained at least one high-confidence polysulfide-compatible cysteine pair (Figure 2). Human and mouse proteomes were each close to 40%. The breadth of positive proteins was therefore not restricted to sulfur-metabolism proteins or to one domain of life. This result describes structural capacity, not modification occupancy, but establishes that extended sulfur connectivity is geometrically accessible across a large fraction of protein structural space.

**Figure 2.**
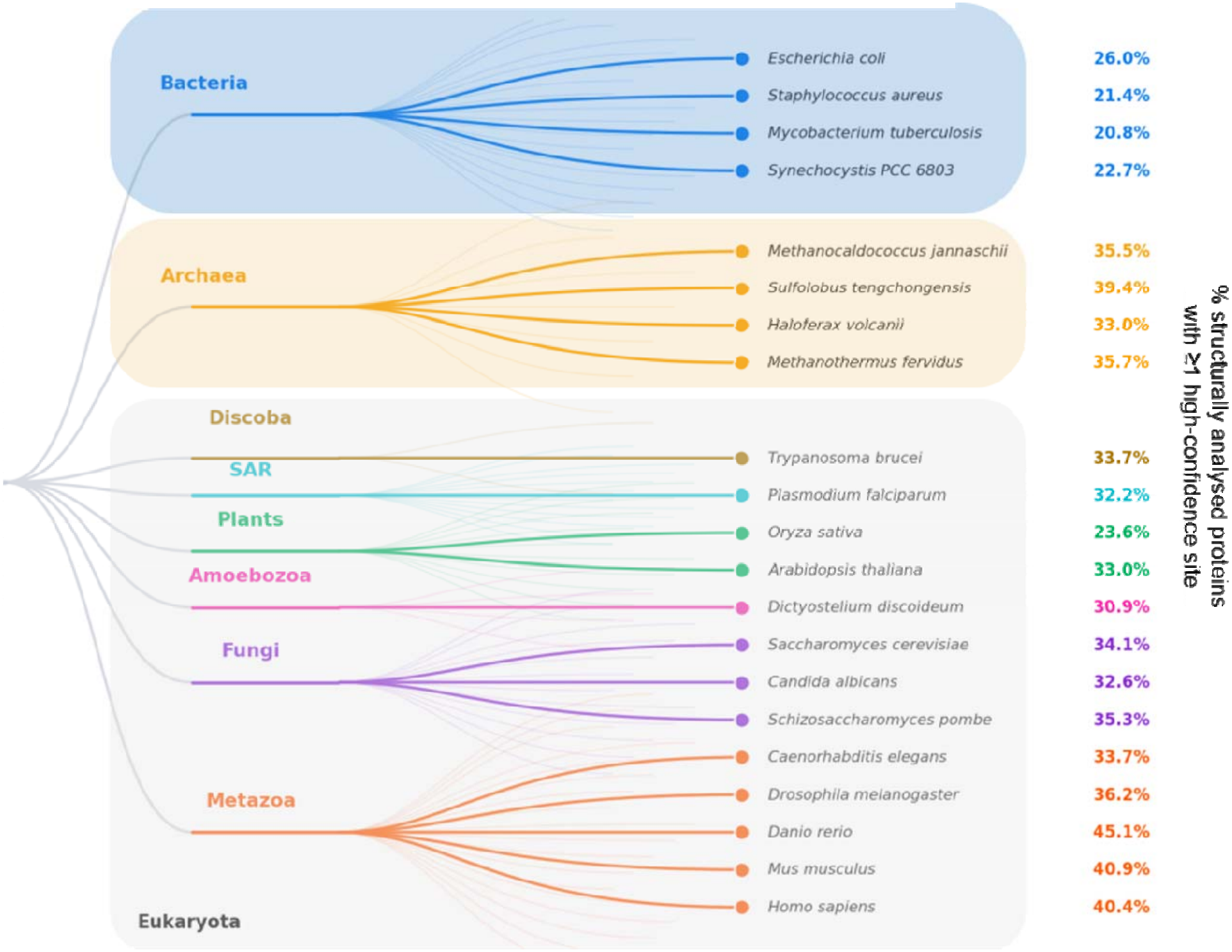
Polysulfide-compatible cysteine architecture is widespread across life. Phylogenetically organised summary of 21 structural proteomes spanning four Bacteria, four Archaea and thirteen Eukaryota. Values show the proportion of structurally analysed proteins containing at least one high-confidence SulfurScan YES site at pLDDT ≥90. Branches and background colours distinguish major domains and eukaryotic clades, illustrating substantial structural capacity for polysulfidation across all sampled lineages.

### Extended polysulfide-compatible cysteine architectures occur across all three domains of life

Domain-level Sγ-Sγ distributions revealed two prominent cysteine-distance populations in Bacteria and Archaea, centred at approximately 3.5–4 Å and 6–7 Å (Fig. 3). The extended population was independently reproduced across all four bacterial and all four archaeal proteomes examined. Eukaryotic proteomes showed a different distribution, dominated by the short-distance population, but retained a smaller population of extended cysteine pairs within the same 5.5–7.0 Å range.

**Figure 3.**
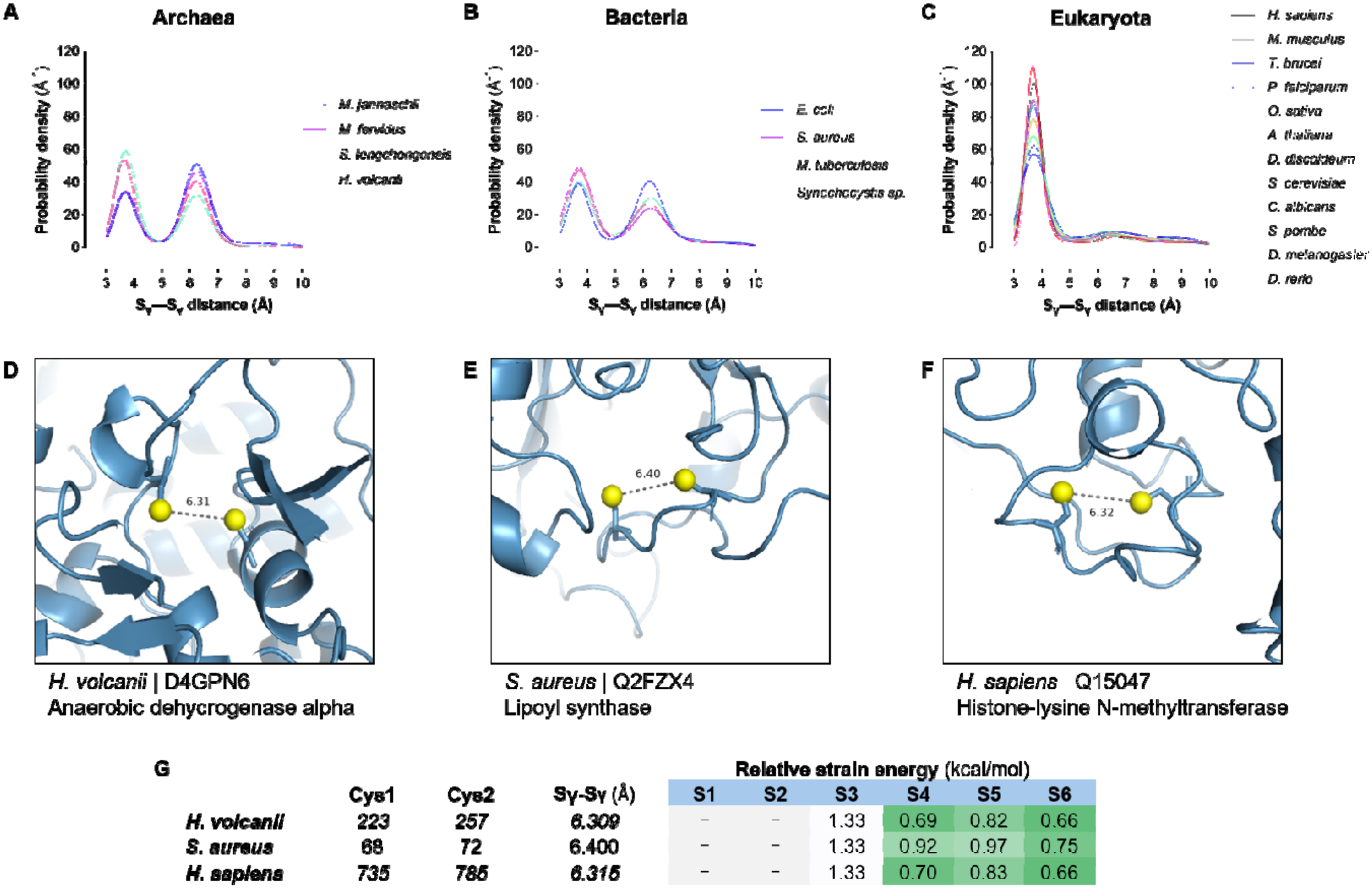
A reproducible extended-distance cysteine population occurs across the three domains of life. Sγ–Sγ distance distributions for high-confidence SulfurScan sites in **(A)** four archaeal, **(B)** four bacterial and **(C)** thirteen eukaryotic proteomes. Dashed vertical lines indicate the distance intervals used to separate compact and extended cysteine-pair populations. Representative structures illustrate extended sites at approximately 6.3–6.4 Å in **(D)** *Haloferax volcanii* anaerobic dehydrogenase α subunit D4GPN6, **(E)** *Staphylococcus* aureus lipoyl synthase Q2FZX4 and **(F)** human histone-lysine N-methyltransferase Q15047. **(G)** Cysteine positions, Sγ–Sγ distances and relative S1–S6 strain energies of **(D-F);** longer S3–S6 bridges are energetically compatible with all three representative structures. Protein structures were rendered using PyMOL V3.0.3.

**Figure 4.**
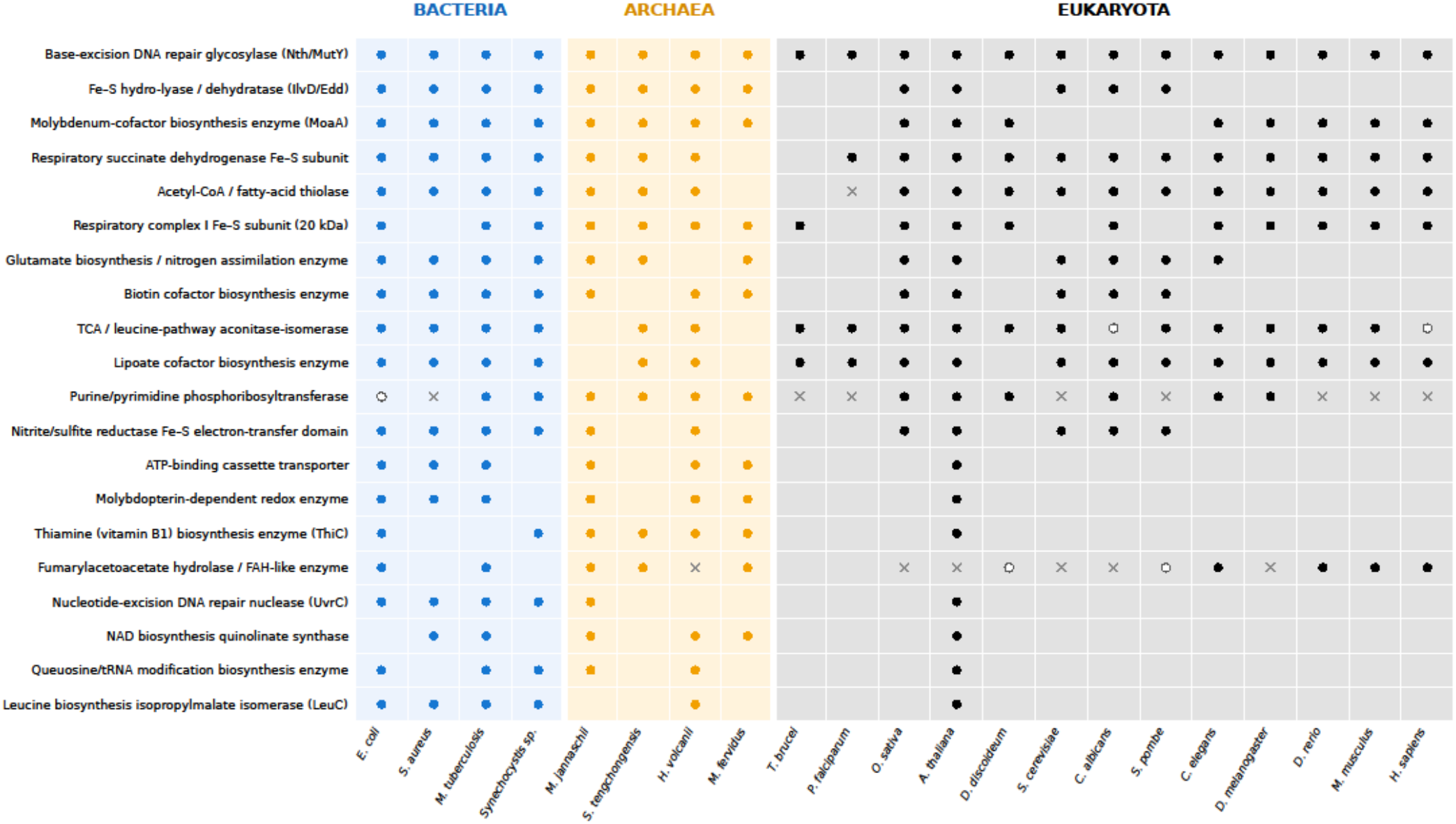
Extended cysteine architecture is organised by protein family, biological function and evolutionary distribution. Family-by-species matrix showing retention of homologously mapped cysteine architectures across four Bacteria, four Archaea and thirteen Eukaryota. Rows are labelled by biological function and include proteins involved in DNA repair, respiratory electron transfer, Fe–S and radical-SAM chemistry, central metabolism, nitrogen assimilation, cofactor biosynthesis and metal-independent processes such as thiolase metabolism. Filled circles indicate retention of a high-confidence 5.5–7.0 Å site; open circles indicate retention of both homologous cysteines with geometry shifted outside the extended class; crosses indicate loss of one or both cysteines; blank cells indicate that no qualifying homologue was identified. Species are ordered phylogenetically within Bacteria, Archaea and major eukaryotic clades.

**Figure 5.**
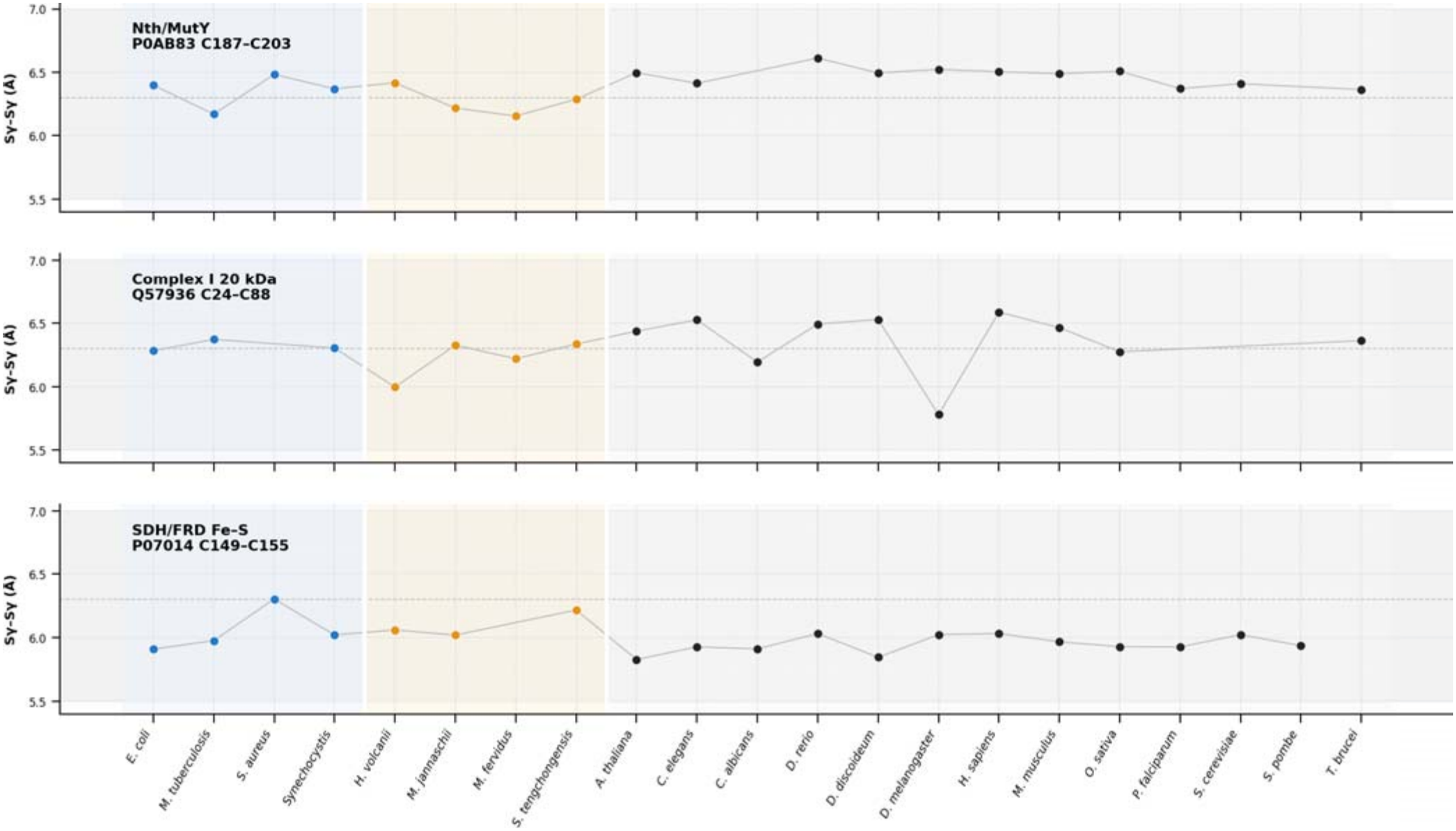
Exact extended cysteine architectures persist across deep evolutionary time. Sγ–Sγ distances for three homologously mapped cysteine pairs traced across bacterial, archaeal and eukaryotic proteins: Nth/MutY DNA glycosylase P0AB83 Cys187–Cys203, the respiratory Complex I 20 kDa Fe–S subunit Q57936 Cys24–Cys88, and the succinate dehydrogenase/fumarate reductase Fe–S subunit P07014 Cys149–Cys155. Species are ordered phylogenetically and grouped by domain; blue, orange and black points denote Bacteria, Archaea and Eukaryota, respectively. The shaded region marks the predefined 5.5–7.0 Å extended-distance class. Missing points indicate that the homologous pair did not meet the extended-site criteria in that species. The limited variation in distance across deeply divergent homologues demonstrates conservation of the cysteine architecture itself, rather than protein-family membership alone.

To determine whether this proteome-scale signal corresponded to comparable local protein geometries, we examined representative high-confidence sites from each domain. An anaerobic dehydrogenase α subunit from *H. volcanii* contained a Cys223-Cys257 pair separated by 6.31 Å; S. aureus lipoyl synthase contained a Cys68-Cys72 pair separated by 6.40 Å; and a human histone-lysine N-methyltransferase contained a Cys735-Cys785 pair separated by 6.32 Å (Fig. 3). Despite occurring in unrelated proteins from different domains, the three sites occupied nearly identical structural and energetic space. SulfurScan returned an S3 relative strain energy of 1.33 kcal mol^−1^ for all three sites, while S4-S6 states ranged from 0.66 to 0.97 kcal mol^−1^. S1 and S2 were not accessible at these separations.

Thus, the extended population observed in structural proteomes corresponds to recurrent protein geometries that fall within a low-strain region for extended sulfur connectivity. These examples do not establish evolutionary conservation of a homologous site or chemical occupancy by a polysulfide; rather, they show that similar polysulfide-compatible cysteine architectures recur independently in Bacteria, Archaea and Eukaryota.

### Extended sites are concentrated in defined protein families

Extended sites were not distributed uniformly across protein annotations. Family analysis identified recurrent architectures in DNA repair, respiratory electron transfer, iron-sulfur enzymes, radical-SAM proteins, central metabolism, nitrogen assimilation and cofactor biosynthesis. Enrichment was initially tested with one-sided Fisher exact tests and Benjamini-Hochberg correction, and repeated at progressively stricter minimum-distance thresholds. Adjusted protein-level analysis indicated that family enrichment persisted after controlling for protein length, cysteine count, the number of analysed pair opportunities and species.

The functional distribution was particularly notable in Archaea, where extended sites repeatedly occurred in proteins linked to DNA repair, electron transfer and chemically demanding Fe-S or radical reactions. In Eukaryota, the extended population was reduced in relative abundance but retained in identifiable homologous families. This pattern is consistent with persistence of an ancient extended architecture within larger eukaryotic proteomes that also contain expanded short-distance cysteine architectures.

### Corrected evolutionary tracing identifies exact sites retained across life

SulfurScanBot v0.0.7 was used to distinguish family-level recurrence from conservation of the same homologous cysteine site. The final analysis used 21 audited species, pLDDT ≥90 and the 5.5-7.0 Å extended class. One representative homologue per target species was selected by sequence-alignment score followed by accession as a deterministic tie-break, without reference to the SulfurScan result. Reference cysteines were mapped through the alignment into canonical target-protein coordinates, and every reference site was required to pass exact self-validation against its source database record. The complete run generated 41,448 homologue-level comparisons.

The strongest cross-domain site occurred in the Nth/MutY DNA-repair family. The E. coli reference pair P0AB83 Cys187-Cys203 was retained in 4/4 bacterial, 4/4 archaeal and 11/13 eukaryotic proteomes. Across the 19 species retaining the extended state, Sγ-Sγ separation was 6.40 ± 0.12 Å. The small variance across deeply divergent proteins indicates conservation of a precise structural geometry, not simply retention of two cysteine residues somewhere within a homologous domain.

Independent retained architectures were identified in the Complex I 20 kDa subunit and succinate dehydrogenase/fumarate reductase Fe-S proteins. MoaA and IlvD/Edd showed broad prokaryotic conservation with partial eukaryotic persistence, while HdrC and DPH1/DPH2 contributed an archaeal-focused component. These examples identify an ancient core of exact sites together with lineage-specific retention and expansion.

### Extended-site retention exceeds a simple family-presence observation

Several controls were built into the evolutionary analysis. The same homologue-selection and residue-mapping procedure was applied to 3.0-4.5 Å short-distance sites. Alignment-score and pLDDT sensitivity analyses tested whether conservation depended on permissive thresholds. Canonical species auditing removed duplicated or incorrect species records. Local sequence inspection and structural superposition were prioritised for Nth/MutY, Complex I and SDH/FRD. Critically, results were reported separately as family-level retention, exact homologous-site retention and chemical occupancy. Only the first two are established computationally here.

## Discussion

SulfurScan reveals that the capacity to form extended cysteine-cysteine linkages is widespread and evolutionarily organised. The central result is not simply that many cysteine pairs fall within a permissive distance. Exact extended geometries persist within homologous proteins across Bacteria, Archaea and Eukaryota, and recurrent sites cluster in defined biological functions. The Nth/MutY site is especially striking: a 6.40 Å architecture is retained with low variance across 19 of 21 species despite deep evolutionary divergence.

These observations challenge a disulfide-centred view of protein cysteine connectivity. Closely positioned cysteines can form canonical disulfides, whereas more distal pairs can in principle be bridged by additional sulfur atoms. If occupied in cells, these linkages could extend redox regulation to protein sites inaccessible to conventional disulfide formation and connect protein state directly to endogenous polysulfur metabolism. The present work does not establish that occupation. It defines where such chemistry is physically plausible and where evolution has preserved the underlying structural capacity.

The family distribution suggests several routes by which extended sulfur connectivity could matter. DNA-repair proteins may use sulfur-dependent geometry to alter lesion recognition or catalytic state.

The enrichment of deeply conserved extended architectures in Fe–S proteins is particularly notable. Their geometry may primarily reflect established metal coordination, but it also raises the testable possibility that reactive sulfur chemistry modulates ancient Fe–S centres. The presence of similarly conserved architectures in metal-independent proteins, including thiolases, demonstrates that extended geometry is not restricted to Fe–S coordination. Radical-SAM and cofactor-biosynthesis proteins provide further contexts in which sulfur handling is intrinsic to function. These associations are hypotheses generated by the structural landscape, not mechanistic conclusions.

SulfurScan has clear limitations. MM2 models approximate small-molecule sulfur-chain strain and do not model full protein dynamics, solvent, protonation, covalent reaction pathways or kinetics [7]. The obstruction screen tests only the static direct path and may over-penalise flexible sites or under-represent curved-chain sterics. AlphaFold side-chain coordinates remain predictions even at high pLDDT. Homology mapping is sensitive to paralogy, alignment and domain architecture, although v0.0.7 uses deterministic selection, exact source validation and explicit lost/mapped states to reduce bias. Finally, geometry cannot assign biological chain length because several sulfur states occupy overlapping energy wells.

These limitations define the next experimental step. The highest-priority sites are those combining exact evolutionary retention, high-confidence local geometry, accessible cysteines and a tractable biochemical function. Direct analysis by intact, top-down or linkage-preserving mass spectrometry, isotope tracing, targeted mutagenesis and high-resolution structure can establish whether Cys-S⍰-Cys is occupied and whether the linkage changes activity. SulfurScan therefore provides a map for experimental discovery rather than a substitute for chemical evidence.

In summary, the structural proteomes examined here encode a broad and conserved capacity for extended sulfur connectivity. SulfurScan and SulfurScanBot identify exact cysteine architectures that have persisted across evolution and provide a reproducible route from polysulfide chemistry to testable protein sites. The results support a model in which the canonical disulfide may be one member of a wider family of biologically encoded cysteine-cysteine linkages.

## Methods

### Software versions and analysis provenance

Single-protein structural calculations used SulfurScan v0.9.3. SulfurScanBot v0.0.4 performed local proteome scanning, SQLite storage, canonical-pair de-duplication and species-level polysulfidome generation. v0.0.5 supplied initial family and evolutionary modules operating on frozen v0.9.3 predictions; v0.0.6 supported expansion and consolidation of the multispecies dataset; and v0.0.7 (evolution_v007.py) generated the corrected 21-species species audit, deterministic homologue trace, exact-site summaries and final exports. Later versions did not modify the v0.9.3 S1-S6 energy profiles or primary pair calculations.

### Polysulfide strain-energy profiles

Dimethyl disulfide and dimethyl polysulfides containing one to six intervening sulfane sulfur atoms were constructed in ChemDraw and transferred to Chem3D (ChemOffice 26). Structures were minimised with the MM2 force field using a minimum RMS gradient of 0.010. At each sampled terminal-sulfur separation, the two terminal sulfur positions were constrained and all other atoms were allowed to move. Each S1-S6 series was normalised independently to its minimum energy, ΔE_strain_(d,n)=E(d,n)-E_min_(n). The final dataset contained 340 distance-energy points. Interpolation was used only within the calculated range of each series; no extrapolation was performed

### Structure parsing and cysteine-pair calculation

PDB and mmCIF coordinates were parsed with Bio.PDB.PDBParser and Bio.PDB.MMCIFParser [10-12]. CYS and CSS residues were retained only when an SG atom was explicitly resolved. For CSS, SG remained the protein-derived endpoint and any additional sulfur was metadata. Every unique pair within a structural model was evaluated once. The Euclidean distance between SG coordinates was calculated in ångströms. Proteome-scale analysis used intrachain pairs. Interchain pairs were retained only as geometric observations because an asymmetric unit may not represent the biological assembly.

### Energetic assignment and obstruction

Each observed Sγ-Sγ separation was evaluated independently against all six strain profiles. YES required at least one state with ΔE_strain_ ≤2.5 kcal mol^−1^; MAYBE required at least one state ≤5.0 kcal mol^−1^ but none ≤2.5 kcal mol^−1^; NO indicated no calculable state ≤5.0 kcal mol^−1^. For energetic YES or MAYBE pairs, a direct-path screen calculated the shortest Euclidean distance from every non-hydrogen protein atom to the finite Sγ-Sγ line segment. Water, hydrogen, deuterium and endpoint-proximal regions were excluded. A protein atom within 1.70 Å produced an Obstructed call. Obstructed sites remained in the database but were excluded from the primary YES set.

### Structural confidence and experimental metadata

For AlphaFold models, coordinate B-factors were interpreted as residue-level pLDDT and recorded independently at both cysteine SG atoms [8, 9]. Primary analyses required pLDDT ≥90 at both endpoints; ≥70 and ≥80 were used for sensitivity analyses. pLDDT was not incorporated into ΔE_strain_. Experimental B-factors were retained as metadata and were not interpreted as pLDDT. Resolution was parsed from PDB REMARK 2 or relevant mmCIF X-ray or cryo-EM fields where available.

### Proteomes and structural data

The final dataset contained *Escherichia coli, Staphylococcus aureus, Mycobacterium tuberculosis* and *Synechocystis sp*.; *Methanocaldococcus jannaschii, Methanothermus fervidus, Haloferax volcanii* and *Sulfolobus tengchongensis;* and *Saccharomyces cerevisiae, Schizosaccharomyces pombe, Candida albicans, Dictyostelium discoideum, Plasmodium falciparum, Trypanosoma brucei, Caenorhabditis elegans, Drosophila melanogaster, Danio rerio, Arabidopsis thaliana, Oryza sativa, Mus musculus* and *Homo sapiens*. Proteome membership, sequences and annotations came from UniProt [13]. Predicted structures came from AlphaFold Protein Structure Database v6, synchronised to UniProt release 2025_03. Principal datasets were accessed 14-16 November 2026 [9]. Exact taxonomy, proteome and archive identifiers are recorded in the frozen species audit.

### SulfurScanBot database, eligibility and de-duplication

Official AlphaFold bulk archives were used where available, cached and indexed locally. SulfurScanBot processed proteins in parallel and committed completed records immediately to SQLite. Proteins with fewer than two cysteines were recorded as ineligible. All YES, MAYBE, NO and Obstructed pair outcomes were retained. For overlapping AlphaFold fragments, local residue coordinates were mapped to global positions and duplicate global cysteine pairs were collapsed into a canonical table. The representative record prioritised highest minimum endpoint pLDDT, then non-obstructed status, then the earliest fragment as a deterministic tie-break.

### Species summaries and distance distributions

The primary structural polysulfidome comprised canonical intrachain YES pairs with pLDDT ≥90 at both cysteines. Species summaries reported structural coverage, analysed canonical pairs, YES sites, positive proteins, sites per 1,000 analysed pairs, positive-protein prevalence, sites per positive protein, Sγ-Sγ and S1-S6 distributions and extended-site fractions. Fixed 1-Å lower-inclusive, upper-exclusive bins were used. Relative distributions were normalised within species where proteome landscapes were compared.

### Family analysis

Families were assigned from UniProt [13] and supplemented with InterPro or Pfam where required [14, 15]. Initial analyses required at least ten structurally analysed proteins per family. Family positivity was compared with all proteins outside the family using one-sided Fisher exact tests, Haldane-Anscombe correction where required and Benjamini-Hochberg multiple-testing adjustment [16]. Analyses were repeated at progressively stricter Sγ-Sγ thresholds. Adjusted family enrichment was assessed at protein level while controlling for log protein length, cysteine count, log analysed-pair opportunities and species. Family-specific effects were reported as adjusted odds ratios with 95% confidence intervals, and *P* values were corrected across tested families using the Benjamini–Hochberg procedure.

### Evolutionary tracing

The corrected v0.0.7 analysis defined extended reference sites as canonical bacterial or archaeal YES pairs with pLDDT ≥90 and 5.5 ≤ Sγ-Sγ <7.0 Å. A 3.0-4.5 Å short-distance control set was processed identically. One representative homologue per target species was chosen using sequence-alignment score followed by accession, without reference to structural outcome. Reference cysteine positions were propagated through the alignment into target coordinates. Each source site underwent exact self-validation. Species-level outcomes were encoded as extended, retained outside the extended range, mapped/lost or unavailable. Exact-site breadth was summarised across four bacteria, four archaea and thirteen eukaryotes. The final trace contained 41,448 homologue-level rows.

For each reference protein, candidate homologues were identified from the locally retained sequence and protein-family annotations. Protein sequences were aligned pairwise using Bio.Align.PairwiseAligner in Biopython v1.88, using global alignment with a match score of +2, mismatch score of −1, gap-opening penalty of −8 and gap-extension penalty of −0.5; no substitution matrix was used. For each reference-site × target-species comparison, one representative family member was selected solely by highest alignment score, with UniProt accession used as a deterministic tie-break. Selection was independent of cysteine retention, SulfurScan classification and Sγ–Sγ distance, preventing preferential selection of paralogues that happened to retain the predicted architecture. Reference cysteine positions were then mapped through the aligned sequence blocks into canonical target-protein coordinates.

### Computational environment and reproducibility

Analyses were performed on Microsoft Windows using Python 3.12.10 (64-bit; MSC v.1943), Biopython 1.88 and SQLite 3.49.1 via Python sqlite3 [11]. The primary v0.0.7 source outputs were Fig6_00_species_audit.csv, Fig6_01_validation_report.csv, Fig6_02_non_euk_family_breadth.csv, Fig6_03_site_retention_summary.csv, Fig6_04_site_species_matrix.csv, Fig6_05_full_homologue_trace.xlsx and Fig6_10_extended_summary_collapsed.csv. The frozen source code, SQLite database, commands, package versions and complete output directory will be archived with the preprint.

## Data and code availability

SulfurScan and SulfurScanBot are under active development. The exact computational parameters, strain-energy data, structural filtering criteria and source data required to evaluate the analyses reported here are provided with this preprint. The complete software implementation will be released in a versioned public repository upon peer-reviewed publication. Repository links, release identifiers, licences and checksums will be inserted in the final version.

